# Coronavirus infection of myeloid cells leads to gasdermin D-dependent secretion of ISG15

**DOI:** 10.64898/2026.12.23.776373

**Authors:** Mudassir S. Ali, Junji Zhu, Abby R. Kroken, GuanQun Liu, Edward Campbell, Michaela U. Gack, Susan C. Baker, Prabhodh S. Abbineni

## Abstract

Coronavirus infection can trigger innate immune responses and inflammatory pathology, particularly through activation of myeloid cells which secrete immunomodulatory molecules. Interferon-stimulated gene 15 (ISG15) is strongly induced in myeloid cells in response to viral infection and can function intracellularly through ISGylation, or extracellularly as a free, unconjugated immunomodulatory protein. Although extracellular ISG15 is highly abundant in the serum of patients infected with SARS-CoV-2, it is unclear whether the accumulation of extracellular ISG15 is through regulated secretion or passive release from dying cells. Since ISG15 lacks a signal peptide, its export requires an unconventional secretory pathway. We recently found that NLRP3 inflammasome activation in murine macrophages triggered gasdermin D (GSDMD)-dependent ISG15 secretion in a lysis-independent manner [1]. Here, we investigated whether coronavirus infection promotes ISG15 secretion through the NLRP3–caspase-1–GSDMD pathway prior to cell lysis. Using mouse and human myeloid cell models, we found that ISG15 is secreted from infected cells, even when cell lysis is suppressed, implicating regulated secretion of ISG15 from virus-infected myeloid cells. Furthermore, we found that coronavirus infection activated the NLRP3 inflammasome, triggered caspase-1 and GSDMD cleavage, and induced extracellular ISG15 accumulation. Disruption of individual components of the NLRP3–caspase-1–GSDMD pathway impaired ISG15 secretion and expression of the pore-forming N-GSDMD was sufficient to mediate secretion of ISG15. These findings highlight GSDMD as a key conduit for unconventional secretion of ISG15 and implicate a mechanism by which infected myeloid cells may amplify coronavirus-associated inflammation through the secretion of ISG15.

**Summary sentence:** This study highlights GSDMD as a key conduit for unconventional secretion of ISG15 from myeloid cells and implicates a mechanism by which infected cells may amplify coronavirus-associated inflammation through the secretion of ISG15.

## Introduction

The innate immune response provides the first line of defense against viral infection but can drive immunopathology and disease [2–5]. Innate immune defense responses are often driven and amplified by myeloid cells such as macrophages and monocytes, as they sense infection and release inflammatory mediators that coordinate local and systemic immune responses [6]. Consistent with this role, excessive myeloid cell activation is a hallmark of severe coronavirus disease and is associated with inflammatory pathology [7–12]. Therefore, characterizing the release of immunomodulatory proteins during coronavirus infection may reveal mechanisms that shape disease severity and thus provide targets for therapeutic intervention.

One of the proteins most strongly induced in response to viral infection is interferon-stimulated gene 15 (ISG15) [13–15]. Intracellular ISG15 can be covalently conjugated to host and viral proteins through a process called ISGylation to promote an antiviral state within cells [14,15]. Coronaviruses encode papain-like proteases (PLPs) that deconjugate ISG15 through a process called deISGylation, thereby subverting host immune responses while also increasing the amount of free, unconjugated ISG15 inside the cell [16–18]. Previous work has demonstrated the importance of deISGylation during coronavirus infection, revealing that it contributes to the evasion of host innate immunity and, additionally, relieves virus restriction by several host cell metabolic pathways [19–21].

In addition to its intracellular role, unconjugated ISG15 can also be released into the extracellular environment in response to infection and other inflammatory stimuli [22–24]. Extracellular ISG15 is known to act as a cytokine-like immunomodulatory molecule which may contribute to host inflammatory responses [25,26]. Coronavirus infection is one setting in which extracellular ISG15 has been detected. Previous studies have reported high levels of ISG15 in the supernatant of cells infected with SARS-CoV-2 [27], and in the serum of patients with COVID-19 [28,29]. However, whether the accumulation of extracellular ISG15 is a result of regulated secretion or, alternatively, passive release following cell death is unknown. Determining how ISG15 reaches the extracellular space during coronavirus infection is thus important for understanding its potential immunoregulatory role.

ISG15 lacks an N-terminal signal peptide which prevents it from being secreted via the conventional ER-Golgi pathway [30–32]. Instead, ISG15 may be exported through an unconventional protein secretion (UcPS) pathway. We recently reported that, following NLRP3 inflammasome activation in murine macrophages, ISG15 is secreted through gasdermin D (GSDMD) pores in a cell lysis-independent manner [1]. This work revealed that ISG15 behaves similarly to IL-1β, another cytoplasmic protein without a signal sequence, which also is released through GSDMD pores upon NLRP3 activation [33–35].

SARS-CoV-2 infection activates the NLRP3 inflammasome leading to caspase-1 activation and GSDMD pore formation, ultimately inducing pyroptotic cell death in myeloid cells [8,9]. We hypothesized that ISG15 is unconventionally secreted from coronavirus-infected myeloid cells through GSDMD pores following NLRP3 activation, prior to cell death. To test this hypothesis, we established mouse and human myeloid cell model systems of coronavirus infection and assessed the dependence of extracellular ISG15 accumulation on the NLRP3–caspase-1–GSDMD pathway. Because coronavirus-infection has been shown to induce robust cell death [36], we also investigated whether ISG15 secretion occurs before cell lysis.

Here, we demonstrate that coronavirus infection of myeloid cells triggers NLRP3 activation, leading to GSDMD-dependent secretion of ISG15 prior to pyroptotic lysis. Like IL-1β, ISG15 can be secreted via UcPS, as opposed to, merely passive release from dying cells. These findings establish GSDMD as a key conduit for extracellular ISG15 during coronavirus infection.

## Materials and Methods

### Ethics statement

Animal care complied with the ethical standards and guidelines of the Institutional Animal Care and Use Committee (IACUC) at Loyola University Chicago. Procedures were covered by approved protocols 213819 (SCB) and 2024009 (EC). Institutional Review Board review or approval was not required because the study included neither human subjects nor identifiable human participant data.

### Cells, viruses, and reagents

L929 cells used to generate supernatant for differentiating BMDMs were a gift from Dr. Francis Alonzo III (University of Illinois at Chicago). HEK293T cells were obtained from ATCC (ATCC, CRL-3216). THP1 cells were obtained from ATCC (ATCC, #TIB-202). THP1-ACE2 cells were generated by lentiviral transduction of a Tet-on-inducible human ACE2 construct and by selection using puromycin. ACE2 expression was induced in the experiments by adding 1 µg/mL doxycycline 24 h prior to SARS-CoV-2 infection [19]. MHV-A59 (GenBank accession no. AY910861) was previously generated through reverse genetics and its full genome was sequenced [37]. The SARS-CoV-2 K49 strain was rescued from a bacterial artificial chromosome encoding hCoV-19/Germany/BY-pBSCoV2-K49/2020 (GISAID EPI_ISL_2732373) [38], which was provided by Dr. Armin Ensser (Friedrich-Alexander University Erlangen-Nürnberg) and was propagated in Vero E6-TMPRSS2 cells [39]. The following chemicals were used in the study: z-VAD-fmk (Promega, G7231), tetraethylthiuram disulfide (Disulfiram) (TCI Chemicals, B0489), brefeldin A (BFA) (BioLegend, 420601), VX-765 (InvivoGen, inh-vx765i-1), MCC-950 (InvivoGen, inh-mcc), nigericin (Cayman Chemical, 11437), propidium iodide (ThermoFisher, P1304MP), glycine (BioRad, 1610717), and lipopolysaccharide (LPS) (Sigma-Aldrich, L2630).

### Plasmids

3×FLAG-hGSDMD-NT was generated by subcloning a synthesized gBlock (IDT) encoding human GSDMD-NT (1-275 aa) into pcDNA3.1(-) with an N-terminal 3×FLAG tag. pCAGGS-V5-hISG15 has been described previously [20]. 3×Myc-mISG15 was generated by subcloning a synthesized gBlock (IDT) encoding mouse ISG15 into pcDNA3.1(-) with an N-terminal 3×Myc tag. FLAG-mGSDMD-NT was a gift from Judy Lieberman (Addgene plasmid # 80951; http://n2t.net/addgene:80951; RRID:Addgene_80951) [40].

### Bone marrow harvest and differentiation

Bone marrow was isolated from C57BL/6 mice (Jackson Lab; #000664), *Gsdmd^−/−^* mice (Jackson Lab; #32410), *Casp1*^−/−^ mice (Jackson Lab; #016621), *Nlrp3*^−/−^ (Jackson Lab; #021302), and R26-CAG-ASC-citrine mice (Jackson Lab; #030744). Following euthanasia, tibias and femurs were removed and opened at both ends. Centrifugation at 3000 × g for 5 minutes released the marrow, which was then suspended in Hank’s Balanced Salt Solution (Gibco) containing 2% FBS.

To generate BMDMs, 5,000,000 bone marrow cells were added to each non-tissue culture-treated 100 × 25 mm petri dish (Fisher-Scientific, FB0875711). Differentiation medium consisted of DMEM (Corning) containing 30% L929 supernatant, 20% FBS, 50 µM β-mercaptoethanol (Sigma-Aldrich), and 1% each of L-glutamine (Cytiva), penicillin/streptomycin (Fisher-Scientific), sodium pyruvate (Corning), and HEPES (Cytiva). Cultures were maintained at 37°C for 6 days, initially in 15 mL medium, with 10 mL additional medium supplied on day 3. For collection, cells were incubated with 10 mL cold PBS for 30 minutes at 4°C and detached by pipetting. After counting, the differentiated cells were plated in tissue culture-treated plates for experiments.

### TCA precipitation of supernatants and generation of whole cell lysates

BMDMs were plated at 3,000,000 cells per well in 6-well plates the evening before infection. Following a PBS wash, cells were exposed to virus in serum-free Opti-MEM for 1 hour. The inoculum was then removed, cells were washed with PBS, and fresh serum-free Opti-MEM was added for the indicated incubation period. At the experimental endpoint, culture medium was collected and cleared of cells by centrifugation at 300 × g for 5 minutes at 4°C. Whole-cell lysates (WCLs) were prepared immediately after medium collection by adding 300 µL of either RIPA buffer (50 mM HEPES, 200 mM NaCl, 1% NP-40, 0.1% SDS, 1 mM EDTA, and 1× protease inhibitor cocktail [Goldbio]) or Nonidet P-40 (NP-40) buffer (50 mM HEPES, pH 7.4, 150 mM NaCl, 1% [vol/vol] NP-40, 1 mM EDTA, and 1× protease inhibitor cocktail). Lysates were rocked for at least 30 minutes at 4°C and clarified at 18,000 × g for 10 minutes at 4°C. Equal volumes of cleared lysate and 2× Laemmli sample buffer were combined.

Proteins in cell-free supernatants were precipitated overnight at 4°C after addition of 6.1 N trichloroacetic acid (Sigma-Aldrich) at 10% (v/v). Precipitates were recovered at 18,000 × g for 15 minutes at 4°C, and the overlying liquid was discarded. Each pellet underwent three washes with ice-cold acetone: one with 1 mL and two with 500 µL, with centrifugation at 18,000 × g for 5 minutes at 4°C after each wash. Residual acetone was removed in a roto-vac for 10 minutes at 45°C. Pellets were dissolved in 48 µL TCA solubilization buffer containing 4% SDS, 500 mM Tris-HCl (pH 8), 25 mM DTT, and 1× Laemmli sample buffer. After heating for 15 minutes at 95°C, samples were centrifuged at 15,000 × g for 5 minutes at room temperature. The resulting supernatant (SN) samples were kept at −80°C before WB analysis.

### Western blotting and antibodies

Proteins from WCL and SN preparations were separated by SDS-PAGE using either 12% Tris-Glycine gels or Bis-Tris gels. Following semi-dry or wet transfer to PVDF, membranes were blocked in TBST containing 5% milk for a minimum of 1 hour. Primary antibody incubation was performed overnight at 4°C, followed by a 1-hour incubation with HRP-conjugated secondary antibody at room temperature; both antibody solutions were prepared in TBST containing 5% milk. Chemiluminescent detection used SuperSignal West Pico PLUS (Thermo Fisher, 34580), Femto chemiluminescence reagents (Thermo Fisher, 34095), or ECL Western blotting substrate (Thermo Fisher, 32209). Images were acquired with a ProteinSimple FluorChem E System (Bio-Techne) or an ImageQuant LAS 4000 Chemiluminescent Image Analyzer (General Electric).

The following primary antibodies were used for WB: Rabbit anti-GSDMD (1:1000, abcam, ab209845), rabbit anti-GSDMD (1:1000, abcam, ab210070), rabbit anti-cleaved N-terminal GSDMD (1:1000, abcam, ab215203), mouse anti-ISG15 (1:1000, Santa Cruz Biotechnology, sc-166755), rabbit anti-ISG15 (1: 5000, Invitrogen, 703131), mouse anti-β-actin (1:5000, Genscript, A00702-40), mouse anti-β-actin (1:5000, Sigma-Aldrich, A5441), mouse anti-MHV nucleocapsid (1:5000, J.3.3, a gift from John Fleming at University of Wisconsin-Madison), mouse anti-SARS-CoV-2 nucleocapsid (1:1000, CST, 33717), rabbit anti-IL-1β (1:1000, abcam, ab9722), rabbit anti-cleaved-IL-1β (1:1000, CST, 83186S), and mouse anti-caspase-1 (p20) (1:1000, AdipoGen, AG-20B-0042-C100). The following secondary antibodies were used for WB: HRP-conjugated donkey anti-rabbit (1:5000, Jackson ImmunoResearch, 711-035-152), HRP-conjugated goat anti-mouse (1:5000, Southern Biotechnology, 1010-05), HRP-conjugated horse anti-mouse IgG (1:5000, CST, 7076S), and HRP-conjugated goat anti-rabbit IgG (1:5000, CST, 7074S).

### LDH assay

LDH release was used to assess lysis of infected or treated BMDMs and THP1-ACE2 cells. Culture supernatants were cleared at 300 × g for 5 minutes and diluted 1:20 in LDH storage buffer containing 200 mM Tris-HCl (pH 7.3), 10% glycerol, and 1% BSA. RIPA-generated WCLs served as the maximum-lysis reference, while medium alone provided the background control; both were diluted 1:20 in the same storage buffer. The LDH assay (Promega) was carried out in technical triplicate following the manufacturer’s protocol, and luminescence was measured on a Molecular Devices plate reader.

### ISG15 ELISA

Differentiated BMDMs or THP1-ACE2 cells were seeded at a density of 1,000,000 cells/well into 24-well or 12-well plates. Cells were infected with MHV or SARS-CoV-2 at MOI 0.1 in serum-free OPTI-MEM for 1 hour, then washed with PBS and incubated at 37°C with glycine or inhibitor treatments for the indicated durations. Cell-free supernatants were collected and stored at −80°C until analyzed via a commercial mISG15 ELISA kit (CircuLex CY-8091) or hISG15 ELISA kit (Abcam ab303764) according to the manufacturer’s instructions.

### Time-lapse microscopy

Differentiated BMDMs from ASC-Citrine mice were plated on ibidi 8-well chamber slides (ibidi 80826) and infections performed as described above. Images were captured on a Nikon Ti-E inverted microscope equipped with an X-Cite XYLIS XT720S Broad Spectrum LED Illumination System, an Okolab stage-top incubation chamber at 37°C 5% CO2, a DS-Qi2 CMOS camera, and a CFI Plan Apochromat Lambda D 40X air NA 0.95 objective. Images were captured every 15 minutes for 15 hours.

## Results

### Establishing a system to evaluate ISG15 secretion from coronavirus-infected myeloid cells

The mechanism(s) by which ISG15 is released from coronavirus-infected cells are unknown. We hypothesized that ISG15 is secreted via UcPS through GSDMD pores given its lack of a signal peptide sequence. To test our hypothesis, we first established a cell culture system to study ISG15 release in response to coronavirus infection. We focused our investigation on myeloid cells due to their contribution to coronavirus-driven inflammation either in isolation or in conjunction with other cell types [7–12]. As such, we utilized two myeloid cell culture systems: *1)* murine bone marrow-derived macrophages (BMDMs) and *2)* the human monocytic cell line, THP1, expressing the ACE2 receptor (THP1-ACE2). To assess ISG15 secretion, we precipitated supernatants (SN) with trichloroacetic acid (TCA), generated whole cell lysates (WCLs), and assayed both SN and WCLs by Western blotting (WB).

We found that infection of murine BMDMs with the murine coronavirus Mouse Hepatitis Virus-A59 (MHV-A59) resulted in induction of ISG15, deISGylation of intracellular proteins [compare banding pattern evident in LPS treated samples (lanes 10-12) versus MHV-A59 infected samples (lanes 4-9)], and release of extracellular ISG15 (Fig. 1A). Importantly, LPS-treatment of BMDMs induced high levels of intracellular ISG15 but did not promote its secretion (Fig. 1A, lanes 10-12). Similarly, in THP1-ACE2 cells, we observed that infection with SARS-CoV-2 induced ISG15 expression, global intracellular deISGylation, and extracellular ISG15 release, while treatment with LPS alone was not sufficient for ISG15 secretion (Fig. 1B). Together, these data indicate that coronavirus infection of myeloid cells triggers the release of extracellular ISG15.

**Figure 1.**
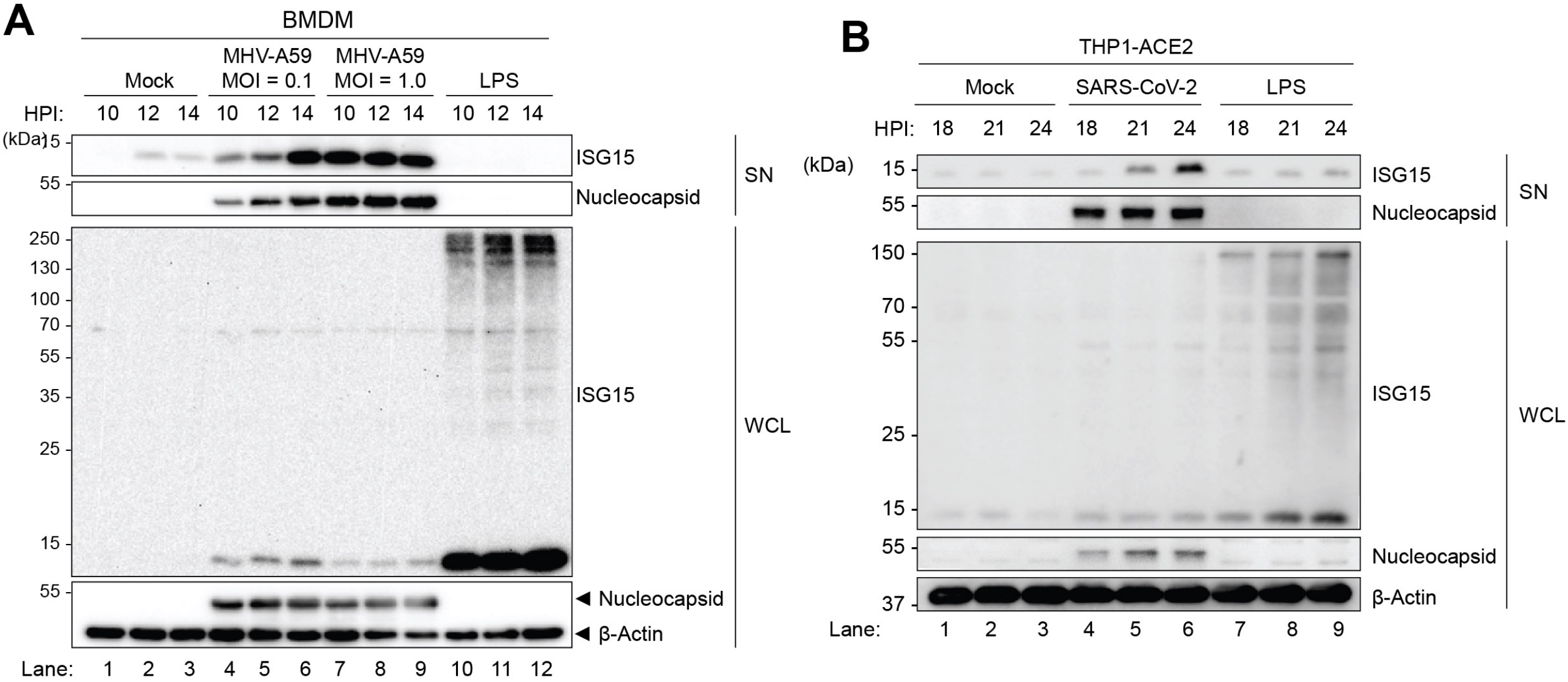
Coronavirus infection of myeloid cells promotes the release of extracellular ISG15. **A** C57BL/6 wild-type (WT) bone marrow-derived macrophages (BMDMs) were either infected with MHV-A59 at the indicated multiplicity of infection (MOI) or stimulated with LPS (0.1 µg/mL) for 1 hour. Cells were incubated at 37°C in serum-free Opti-MEM. At the indicated times, cell-free supernatants (SN) were collected and subjected to trichloroacetic acid (TCA) precipitation, and whole-cell lysates (WCLs) were generated. SN and WCLs were analyzed via Western blot (WB) for the indicated proteins. **B** THP-1-ACE2 cells were either infected with SARS-CoV-2 at an MOI of 0.1 or stimulated with LPS (0.1 µg/mL) for 1 hour. At the indicated times, SN and WCLs were analyzed by WB for the indicated protein. Data is representative of at least two independent experiments.

### ISG15 secretion is independent of cell lysis

Because coronavirus infection of macrophages ultimately leads to pyroptotic cell death [8,36], we wanted to determine if ISG15 was being released into the extracellular space prior to cell lysis. Thus, we asked if inhibition of cell lysis through the addition of 5 mM glycine [41], which is known to delay pyroptotic lysis, altered the release of ISG15. We found that the addition of 5 mM glycine to the media did not affect the release of ISG15 into the supernatant from either MHV-infected BMDMs (Fig. 2A and 2B) or SARS-CoV-2-infected THP1-ACE2 cells (Fig. 2D and 2E), while it was effective in reducing cell lysis in both cell types as measured by extracellular lactate dehydrogenase (LDH) activity (Figs. 2C and 2F). These results are consistent with the idea that ISG15 is secreted from coronavirus-infected cells prior to cell lysis, potentially via an unconventional secretion pathway.

**Figure 2.**
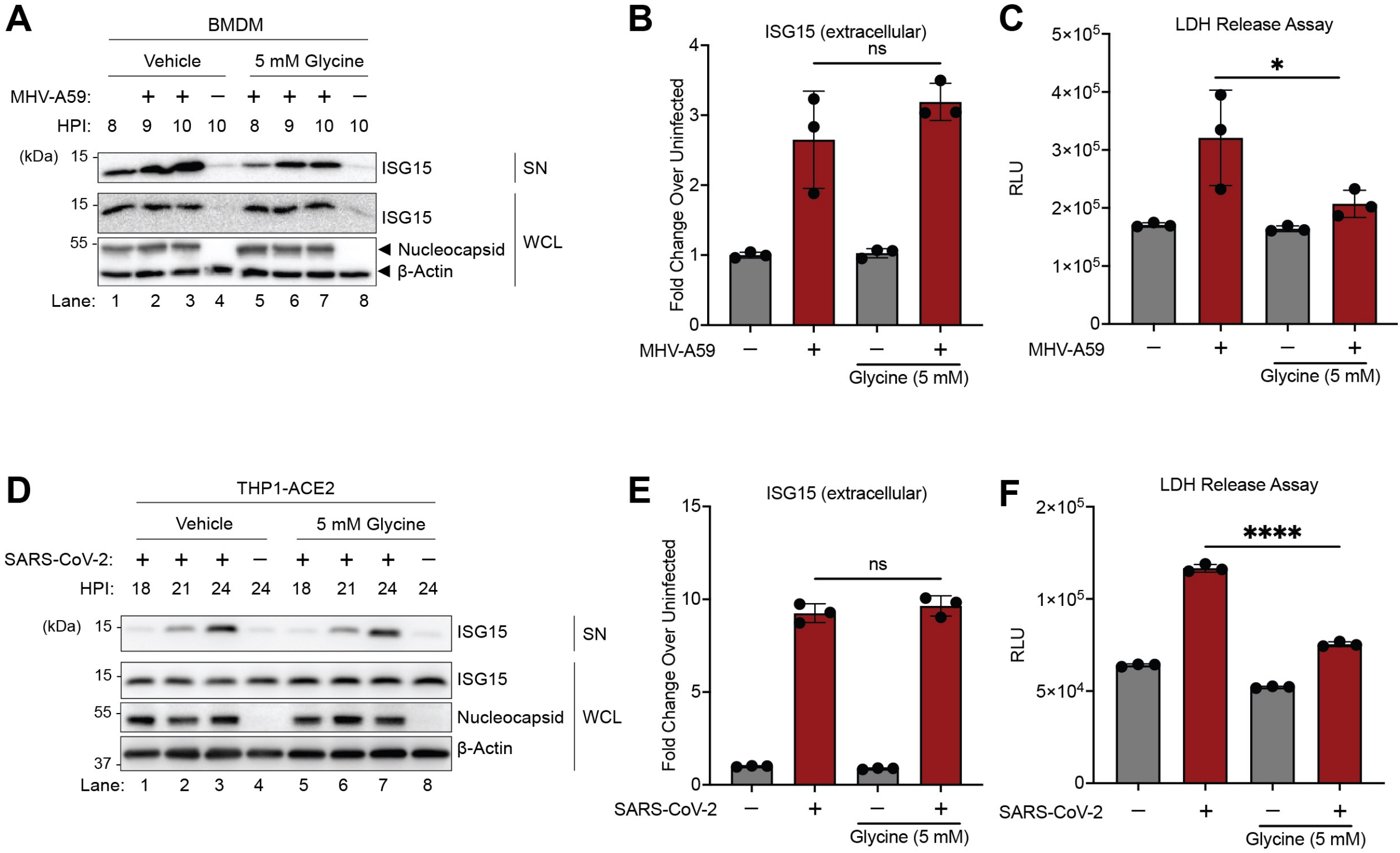
Suppression of cell lysis does not limit ISG15 secretion during coronavirus infection. **A** C57BL/6 BMDMs were infected with MHV-A59 at MOI 0.1 in the absence or presence of 5 mM glycine in serum-free Opti-MEM for 8-10 hours. WCLs and SN were analyzed by WB for the indicated proteins. **B, C** C57BL/6 BMDMs were infected with MHV-A59 at MOI of 0.1 in the absence or presence of 5 mM glycine in serum-free Opti-MEM for 10 h. ISG15 levels in the SN were measured via ELISA (B) and LDH activity in the supernatant was measured using LDH assay (C). **D** THP1-ACE2 cells were infected with SARS-CoV-2 at MOI 0.1 in the absence or presence of 5 mM glycine for 18-24 hours. WCLs and SN were analyzed by WB for the indicated proteins. **E, F** THP1-ACE2 cells were infected with SARS-CoV-2 at MOI 0.1 in the absence or presence of 5 mM glycine in serum-free Opti-MEM for 24 hours. ISG15 levels in the SN were measured via ELISA (E) and LDH activity in the supernatant was measured via LDH assay (F). LDH assays and ISG15 ELISA are presented as the mean +/− SD of technical triplicates. ISG15 ELISA data are presented as fold change over uninfected in absence of glycine. The data were analyzed via one-way ANOVA (*) p<0.05; (****) p<0.0001; (ns) not significant. All results are representative of at least two independent experiments.

### Coronavirus infection induces NLRP3 activation, caspase-1 and GSDMD cleavage, and ISG15 secretion from BMDMs

Previous studies revealed that small, leaderless cytokines, such as IL-1β and IL-18, are secreted from pores that are generated after activation of the NLRP3 inflammasome [33,34,42]. Therefore, we asked if coronavirus infection activates the key mediators of this unconventional secretion pathway. It had been established that SARS-CoV-2 infection of myeloid cells results in NLRP3 activation [8,9], but it was unknown if other model coronaviruses also activate this pathway. Therefore, we assessed whether the murine coronavirus MHV-A59 triggered NLRP3 inflammasome activation akin to SARS-CoV-2 infection.

NLRP3 inflammasome activation involves the oligomerization of the adaptor protein ASC (apoptosis-associated speck-like protein containing a CARD), which assembles into a large, supramolecular complex known as an ‘ASC speck’ that can be visualized using fluorescence microscopy [43]. To assay for ASC speck formation, we infected BMDMs expressing a fluorescently-tagged ASC (ASC-Citrine) and evaluated via microscopy whether coronavirus infection resulted in ASC speck formation. We observed that, starting at 8 hours post-infection (hpi), a subset of infected BMDMs (as determined by syncytia development) displayed ASC speck formation, while uninfected BMDMs did not show any specks (Figure 3A; and time-lapse movie in Supplemental Video 1). Thus, similar to reports on SARS-CoV-2 [8,9], the model coronavirus MHV-A59 stimulates ASC speck formation, which is a prerequisite for NLRP3 inflammasome activation. Immunoblotting confirmed cleavage of caspase-1 and GSDMD in murine coronavirus-infected cells, indicating activation of the NLRP3-caspase-1-GSDMD pathway after infection (Fig. 3B).

**Figure 3.**
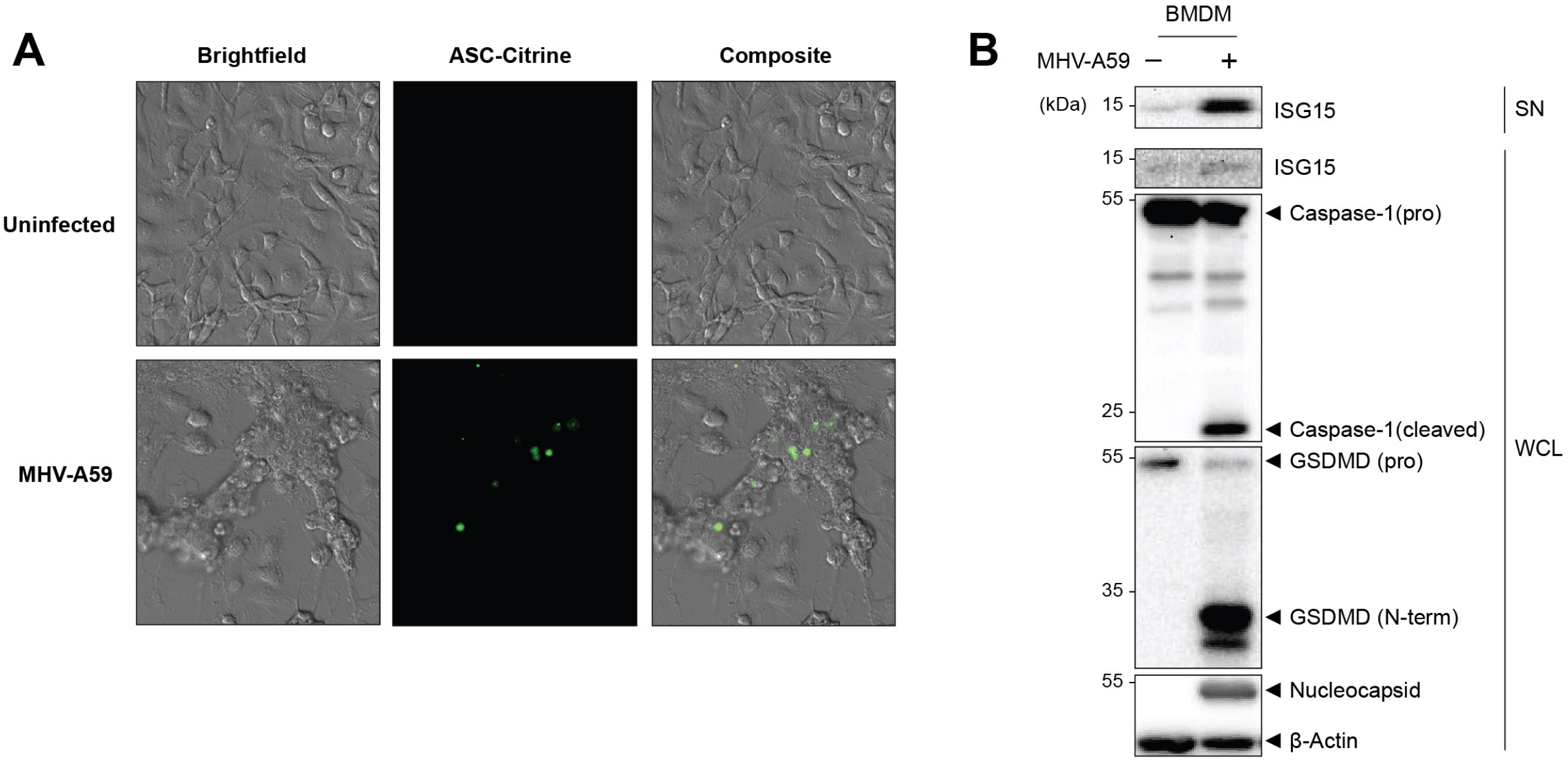
Coronavirus infection of BMDMs triggers ASC-speck formation and triggers ISG15 secretion. **A** C57BL/6 ASC-Citrine BMDMs were infected with MHV-A59 at MOI of 1. Images were captured every 15 minutes for 15 h, and a representative image at 8 hours post-infection (hpi) is shown. Results are representative of 3 independent experiments. **B** C57BL/6 WT BMDMs were infected with MHV-A59 at MOI of 0.1 in the presence of 5 mM glycine in serum-free Opti-MEM. SN and WCLs were analyzed by WB for the indicated proteins. Date are representative of at least 2 independent experiments.

### Pharmacological inhibition of the NLRP3-Caspase-1-GSDMD pathway reduces ISG15 secretion from coronavirus infected cells

Since NLRP3 activation leads to caspase-1 activation and subsequent cleavage of GSDMD [44], we hypothesized that NLRP3 and caspase-1 are both required for ISG15 secretion via GSDMD pore formation. We first utilized a pharmacological approach to determine if the activities of the NLRP3 inflammasome, caspase-1, and GSDMD are required for ISG15 secretion following coronavirus infection. We found that treating both BMDMs and THP1-ACE2 cells with disulfiram, which inhibits GSDMD pore formation and NLRP3 activation [45,46], and z-VAD-fmk, a broad-spectrum caspase inhibitor, resulted in a significant reduction in ISG15 secretion from coronavirus-infected cells (Figs. 4A–D). Additionally, targeting the NLRP3–caspase-1 pathway with either MCC950 or VX-765 significantly reduced ISG15 secretion from both BMDMs and THP1-ACE2 cells (Figs. 4A–D). Together, these data strongly indicate that ISG15 secretion requires the NLRP3-caspase-1-GSDMD axis.

**Figure 4.**
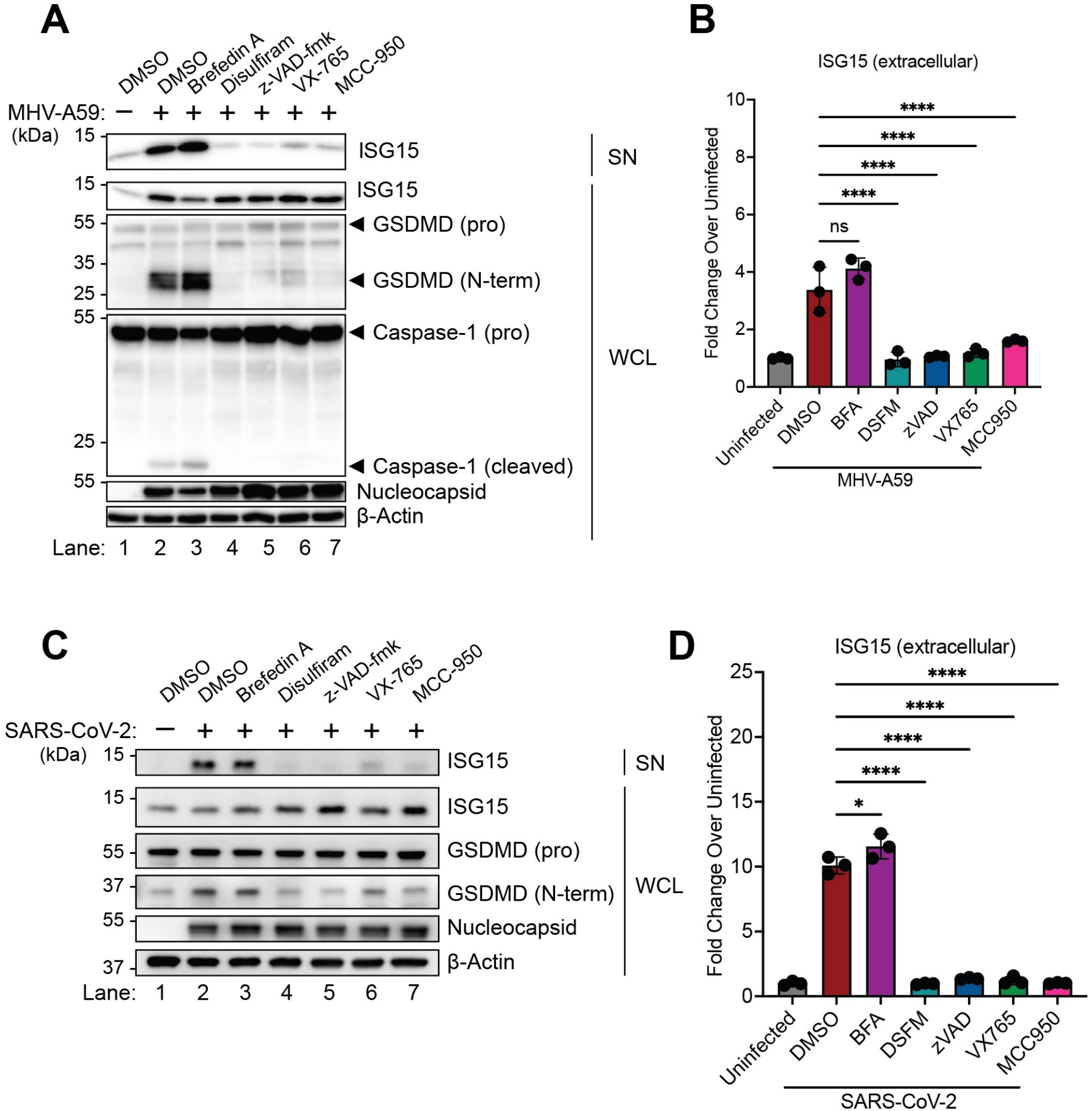
Pharmacological inhibition of the NLRP3–caspase-1–GSDMD pathway inhibits ISG15 secretion. **A,B** C57BL/6 BMDMs were infected with MHV-A59 at MOI 0.1 for 10 h in the presence of 5 mM glycine in serum-free Opti-MEM and either DMSO, 1 µg/mL brefeldin A, 30 µM disulfiram, 20 µM z-VAD-fmk, 10 µM MCC-950 or 20 µM VX-765. SN and WCLs were collected and analyzed by WB for the indicated proteins (A), and ISG15 levels in the SN were measured by ELISA (B). **C, D** THP1-ACE2 cells were infected with SARS-CoV-2 at MOI 0.1 for 18 h, and then treated with either DMSO, 1 µg/mL brefeldin A, 30 µM disulfiram, 20 µM z-VAD-fmk, 10 µM MCC-950, or 20 µM VX-765 for an additional 6 h in the presence of 5 mM glycine in serum-free Opti-MEM. SN and WCLs were collected and analyzed by WB for the indicated proteins (C), and ISG15 levels in the SN were measured by ELISA (D). ISG15 ELISA data are presented as the mean +/− SD of technical triplicates. ISG15 ELISA data are presented as fold change over uninfected. Data were analyzed via one-way ANOVA. (*) p<0.05; (****) p<0.0001; (ns) not significant.

### ISG15 secretion during coronavirus infection requires NLRP3, caspase-1, and GSDMD, and GSDMD-NT is sufficient to induce ISG15 secretion

To corroborate if NLRP3 and caspase-1 are required for secretion of ISG15, we assessed levels of extracellular ISG15 in the supernatant of uninfected and coronavirus-infected WT, *Casp1*^−/−^, and *Nlrp3*^−/−^ BMDMs (Figures 5A and 5B). We observed that coronavirus infection of WT BMDMs resulted in GSDMD processing into the pore-forming 30 kDa fragment which correlated with ISG15 secretion (Figure 5A, lane 2). Importantly, GSDMD processing was ablated and ISG15 secretion was reduced in the absence of NLRP3 or caspase-1 (Figure 5A, lanes 3-6). Quantification of extracellular ISG15 in the supernatant further revealed that loss of caspase-1 or NLRP3 significantly attenuated ISG15 secretion, consistent with a role for inflammasome activation in the secretion of ISG15 from coronavirus-infected cells (Figure 5B). To determine if GSDMD was necessary for ISG15 secretion, we infected WT and *Gsdmd*^−/−^ BMDMs with MHV-A59. Previous evidence has documented that *Gsdmd*^−/−^ BMDMs are highly susceptible to cell death [36]. As such, WT and *Gsdmd*^−/−^ BMDMs were treated with 10 mM glycine and incubated in serum during infection to minimize cell death and thereby passive release of ISG15. We found that there was a significant reduction in the amount of ISG15 released from *Gsdmd*^−/−^ BMDMs compared to WT BMDMs (Fig. 5C), further strengthening that GSDMD is required for the active secretion of ISG15 in coronavirus infection.

**Figure 5.**
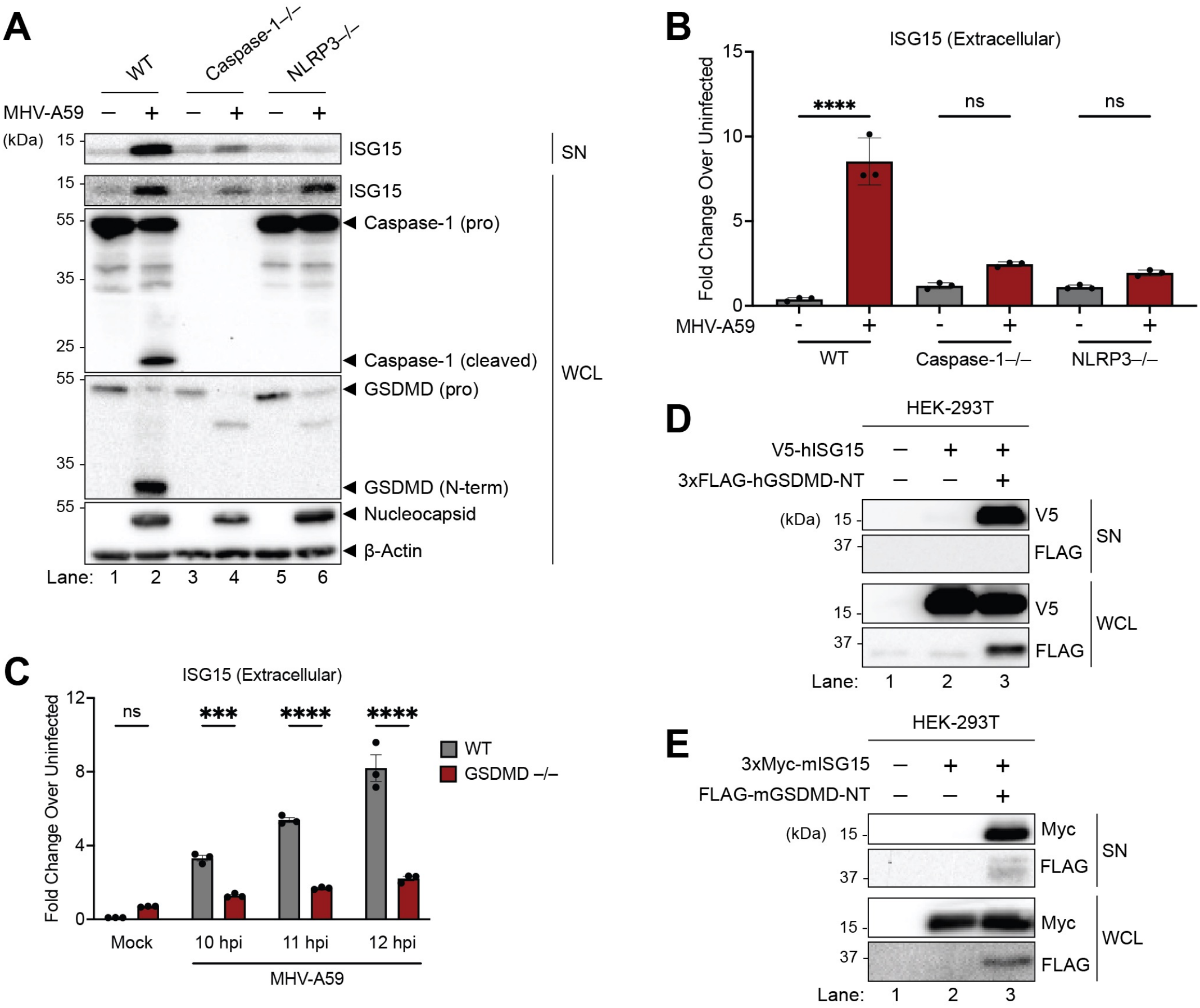
ISG15 secretion is dependent on GSDMD during coronavirus infection. **A,B** C57BL/6 WT, *Casp1*^−/−^, and *Nlrp3*^−/−^ BMDMs were infected with MHV-A59 at MOI of 0.1 in the presence of 5 mM glycine in serum-free Opti-MEM. SN and WCLs were collected at the indicated times. SN and WCLs were analyzed by WB for the indicated proteins (A), and ISG15 levels in the SN were measured by ELISA (B). **C** C57BL/6 WT or *Gsdmd*^−/−^ BMDMs were infected with MHV-A59 at MOI 0.1 in the presence of complete BMDM media and 10 mM glycine. At 12 hpi, cell-free SN were collected, and ISG15 levels were measured by ELISA. **D, E.** HEK293T cells were transfected for 24 h with plasmid DNA encoding V5-hISG15 and 3xFLAG-hGSDMD-NT (D) or 3xMyc-mISG15 and FLAG-mGSDMD-NT (E). SN and WCLs were assayed via WB for the indicated proteins. ISG15 ELISA data are presented as the mean +/− SD of technical triplicates as fold change over uninfected in WT cells. Data were analyzed via one-way ANOVA. (***) p<0.001; (****) p<0.0001; (ns) not significant. All results are representative of at least 2 independent experiments.

Finally, to determine whether the pore forming cleavage product of GSDMD is sufficient for ISG15 release, we transfected HEK293T cells with V5-tagged human ISG15 (hISG15) or Myc-tagged mouse ISG15 (mISG15) in the presence of FLAG-tagged human or mouse GSDMD-NT. We found that ectopic expression of GSDMD-NT was sufficient to drive secretion and accumulation of extracellular ISG15 (Figs. 5D and 5E). Together these data demonstrate that GSDMD is necessary and sufficient to promote ISG15 secretion from coronavirus-infected myeloid cells.

## Discussion

In this study, we identify the NLRP3–caspase-1–GSDMD axis as a key pathway for ISG15 secretion from coronavirus-infected myeloid cells. Genetic and pharmacologic disruption of the pathway reduced the amount of extracellular ISG15, and glycine treatment suppressed cell lysis while still allowing for the continued secretion of ISG15. Together, these findings support a model in which ISG15 can be released through a regulated, GSDMD-dependent process rather than solely through pyroptotic cell lysis.

Our discovery that coronavirus infection results in ISG15 secretion in a GSDMD-dependent manner adds ISG15 to the growing list of GSDMD-secreted proteins that include other leaderless cytokines like IL-1β and IL-18 [33,34]. ISG15 is approximately 15 kDa and thus physically compatible with transport through GSDMD pores akin to IL-1β [47]. More work is needed to elucidate whether ISG15 release is governed by other physical properties such as the charge of, or affinity to, the lipid membrane.

Additionally, previous work has shown that intracellular deISGylases can expand the pool of free intracellular ISG15 by deconjugating ISG15 from target proteins [48]. Consequently, coronavirus-induced deISGylation through the activity of papain-like proteases (PLpro/PLP) may likely enhance ISG15 secretion compared to other viruses lacking enzymes with deISGylase activity. Recent studies have characterized coronaviruses with defects in PLP-mediated deISGylase activity [19,49]. Whether these defects in PLP-mediated deISGylation coincides with less ISG15 secretion remains to be determined.

Of note, other studies have observed that SARS-CoV-2 infection leads to delayed pyroptosis through cleavage of GSDMD into an inactive state [50–52]. However, we observed that GSDMD is ultimately cleaved into its pore-forming p35 fragment, likely when the NLRP3 inflammasome is engaged later in infection resulting in caspase-1–mediated cleavage of GSDMD (Figure 3B). Detailed kinetic analysis is needed to define the temporal relationship between GSDMD inactivation and terminal GSDMD pore formation.

Despite the focus on macrophages in this study, more work is needed to define whether other cell types secrete ISG15 in response to inflammatory stimuli or other viral infections and, if so, by what mechanism(s). Notably, a recent study demonstrated in a mouse model of post-acute sequelae of COVID-19 (PASC) that alveolar macrophages contributed to chronic disease through the persistent secretion of IL-1β through GSDMD pores [53]. The same group also previously demonstrated a role for IL-1β in driving post-viral sequelae following IAV infection in mice [54]. Thus, investigating the impact of GSDMD-mediated ISG15 secretion in the pathogenesis of PASC and other post-viral lung sequelae would be very informative.

Finally, the function of secreted ISG15 remains poorly characterized. Previous studies have shown that extracellular ISG15 can signal through the integrin LFA-1 [55]. Whether this signaling axis, or additional ISG15 receptors, contributes to the pathological cytokine storm associated with acute coronavirus infection remains to be determined.

In summary, our findings support a model in which coronavirus-induced NLRP3 inflammasome activation promotes caspase-1–mediated GSDMD processing and unconventional ISG15 secretion from myeloid cells. This pathway provides a potential link between detection of coronavirus infection and immune signaling through the activity of extracellular ISG15. Determining the function of secreted ISG15 in primary human cells and in vivo will be essential for establishing whether it protects against coronavirus infection or contributes to inflammatory pathology, thereby providing potential avenues for therapeutic intervention.

## Acknowledgements

We thank Dr. Zachary Resko for his TCA precipitation protocol that was instrumental in this work. We thank Dr. Dorothy Sojka and her lab for their initial help in harvesting mouse bone marrow. We thank Dr. Gary Dorn for assistance with the *Gsdmd*^−/−^, *Casp1*^−/−^, *Nlrp3*^−/−^, and R26-CAG-ASC-Citrine mice from which we harvested bone marrow. This work was funded by the U.S. National Institutes of Health (grants R01 EY034239 to ARK, R37 AI087846 to MUG, and R01 AI159945 to SCB).

## Author Contributions

This study was conceptualized by MSA. Experiments were designed by MSA, JZ, PSA, MUG, and SCB. Experiments were performed by MSA, JZ, ARK, with MSA investigating the mechanism of mouse ISG15 secretion in murine BMDMs and HEK293T cells; JZ investigating the mechanisms of human ISG15 secretion in human macrophages and HEK293T cells; ARK performing the time lapse microscopy. Results were analyzed by MSA, JZ, ARK, PSA, MUG and SCB. Project administration and oversight was provided by ARK, PSA, MUG, and SCB. Key reagents were provided by EC and GL. MSA wrote the initial draft of the manuscript and all authors edited the manuscript.

## Data Availability

All data supporting the findings of this study are included within the manuscript and its supplementary material. The primary data are available from the corresponding author upon reasonable request.

## Supplemental Video 1. ASC-speck formation in BMDMs following MHV-A59 infection

C57BL/6 ASC-Citrine BMDMs were mock-infected or infected with MHV-A59 at MOI of 1. Brightfield and green fluorescence images were captured every 15 min over a 15 h period and overlaid to generate a time-lapse video comparing mock‒ and MHV-A59‒infected BMDMs. Results are representative of 3 independent experiments.

